# Replication-coupled histone genes avoid transcription-replication conflicts

**DOI:** 10.64898/2026.12.11.773406

**Authors:** Weifang Wu, Jacob E. Greene, Richard O. Adeyemi, Kami Ahmad, Steven Henikoff

## Abstract

Replication-coupled histone genes must be transcribed at exceptionally high levels during S phase to supply histones for nascent chromatin assembly. Such dense transcription would be expected to generate transcription-replication conflicts. However, using a genomic strategy to directly map conflicts, we detected no conflicts at histone genes in unperturbed human cells. Topoisomerase I inhibition induces conflicts at other highly transcribed genes but not at histone genes. Histone gene transcription peaks in early S phase and declines by the time these genes replicate in mid-S phase. ATR kinase localizes to histone genes in mid-S phase and promotes dispersal of a transcriptional coactivator from these genes. Unlike canonical ATR recruitment to single-stranded DNA at stalled replication forks, ATR binding at histone genes is independent of single-stranded DNA. Despite prolonged coactivator retention into mid-S phase upon ATR inhibition, histone genes lack conflicts. Our findings suggest that histone gene transcription inhibits local DNA replication to avoid conflicts.

## Introduction

Transcription and DNA replication occur on the same DNA template and must be coordinated to sustain gene expression while faithfully duplicating the genome. Conflicts between RNA polymerase and the DNA replication machinery (known as the replisome) can disrupt transcription, impede replication, and damage DNA^1^. This challenge is particularly acute at highly transcribed genes, where dense RNA polymerase occupancy increases the likelihood of transcription-replication conflicts^2,3^.

Replication-coupled histone genes must be transcribed at exceptionally high levels during S phase to supply histones for packaging newly replicated DNA into chromatin. Deregulation of histone gene expression impairs DNA replication, disrupts cell-cycle progression and compromises genome stability^4–6^. These genes nucleate phase-separated nuclear compartments termed histone locus bodies (HLBs), where histone gene transcription and specialized 3′-end RNA processing take place^7,8^. Phosphorylation of the histone gene transcription factor NPAT by cyclin E–CDK2 promotes the burst of histone gene transcription at the G1/S transition^9^. Using direct mapping of transcription bubbles generated by active RNA polymerase II (Pol II), we recently showed that replication-coupled histone genes are among the most transcriptionally active protein-coding genes in human cells and that the HLB-localized NPAT transcription factor is juxtaposed to transcription bubbles at these genes^36^. Transcription of histone genes is tightly coupled to S phase, but how their transcription is coordinated with replication of the histone loci themselves remains unknown.

Ataxia telangiectasia and Rad3-related (ATR) kinase is a master regulator of the DNA damage response and is recruited through ATR-Interacting Protein (ATRIP) to replication protein A (RPA)-coated single-stranded DNA (ssDNA)^10,11^. Surprisingly, a recent study shows that ATR also accumulates at HLBs in unperturbed mid-S phase human cells and promotes the dissolution of large transcriptional condensates formed at HLBs. ATR localization to the HLB occurs without detectable local enrichment of RPA, ATRIP, or DNA damage markers^12^. These findings motivated us to examine how ATR affects transcription-replication coordination at histone genes.

Understanding how transcription and replication are coordinated requires mapping transcription-replication conflicts across the genome. Imaging-based proximity ligation assays reveal proximity between RNA polymerase and replication forks but cannot identify where conflicts occur in the genome^13,14^. R-loop mapping has been used as an indirect readout of conflicts, but R-loops can arise independently of conflicts^15,16^. TRIPn-Seq maps Pol II association with newly replicated DNA, but Pol II can bind this DNA after the replication fork has passed^17^. Direct mapping of the co-occupancy of RNA polymerase and the DNA replication machinery on chromatin will enable us to identify where conflicts occur and quantify their levels at individual genomic loci.

Here, we adapted MNase-based chromatin profiling followed by Chromatin ImmunoPrecipitation (CUT&RUN.ChIP)^18^ to directly map transcription-replication conflicts at high genomic resolution by profiling Pol II and PCNA co-occupancy on native chromatin. We found that densely transcribed replication-coupled histone genes did not undergo conflicts, even when conflicts were induced at other highly transcribed genes. The lack of conflicts at histone genes cannot be explained by co-directional transcription and replication. Instead, histone genes occupy mid-S phase replication domains flanked by early-firing replication initiation zones. Histone gene transcription peaks in early S phase and then declines by the time these genes replicate. ATR, previously shown to downregulate histone gene expression, accumulates at HLBs during mid-S phase^12^. Using KAS-CUT&Tag to directly map ATR association with ssDNA, we show that ATR specifically occupies histone genes independently of ssDNA, in contrast to its canonical ssDNA-dependent recruitment in response to replication stress. Although ATR inhibition prolongs retention of the transcriptional coactivator MED1 at HLBs into mid-S phase, conflicts still do not accumulate at histone genes. Together, our results suggest that delaying replication until after transcription declines contributes to conflict avoidance at histone genes.

## Results

### Pol II–PCNA CUT&RUN.ChIP for direct mapping of transcription-replication conflicts

To map transcription-replication conflicts at high genomic resolution, we adapted CUT&RUN.ChIP^18,19^. CUT&RUN.ChIP uses antibody-targeted MNase cleavage to selectively release native chromatin fragments associated with one protein, which are then enriched by native chromatin immunoprecipitation (ChIP) for a second protein, thus mapping their co-occupancy genome-wide. We recently used CUT&RUN.ChIP to distinguish specific protein associations with Pol II at different genomic loci. Serine-5-phosphorylated Pol II (Pol II-Ser5p) broadly co-occupied active gene promoters with the Pol II core subunit RPB3, whereas its co-occupancy with the histone gene transcription factor NPAT was specific to replication-coupled histone genes^20^.

To directly detect transcription-replication conflicts, we mapped Pol II–PCNA co-occupancy by performing CUT&RUN targeting Pol II-Ser5p, followed by native ChIP for proliferating cell nuclear antigen (PCNA), the DNA sliding clamp at replication forks^21^(**Fig. 1a**). Parallel ChIP for RPB3 and ChIP with IgG from Pol II-Ser5p-targeted CUT&RUN input served as positive and negative controls, respectively. To examine whether this approach detects conflict accumulation, we treated GM12878 cells for 1 hour with camptothecin (CPT), a topoisomerase I poison known to induce nucleus-wide conflicts^22,23^. We first characterized transcribed protein-coding genes as those whose promoters ranked in the top 20% by normalized Pol II-Ser5p CUT&RUN input counts expressed as a fraction of the maximum (n = 3,859; **Fig. 1b**).

**Fig 1.**
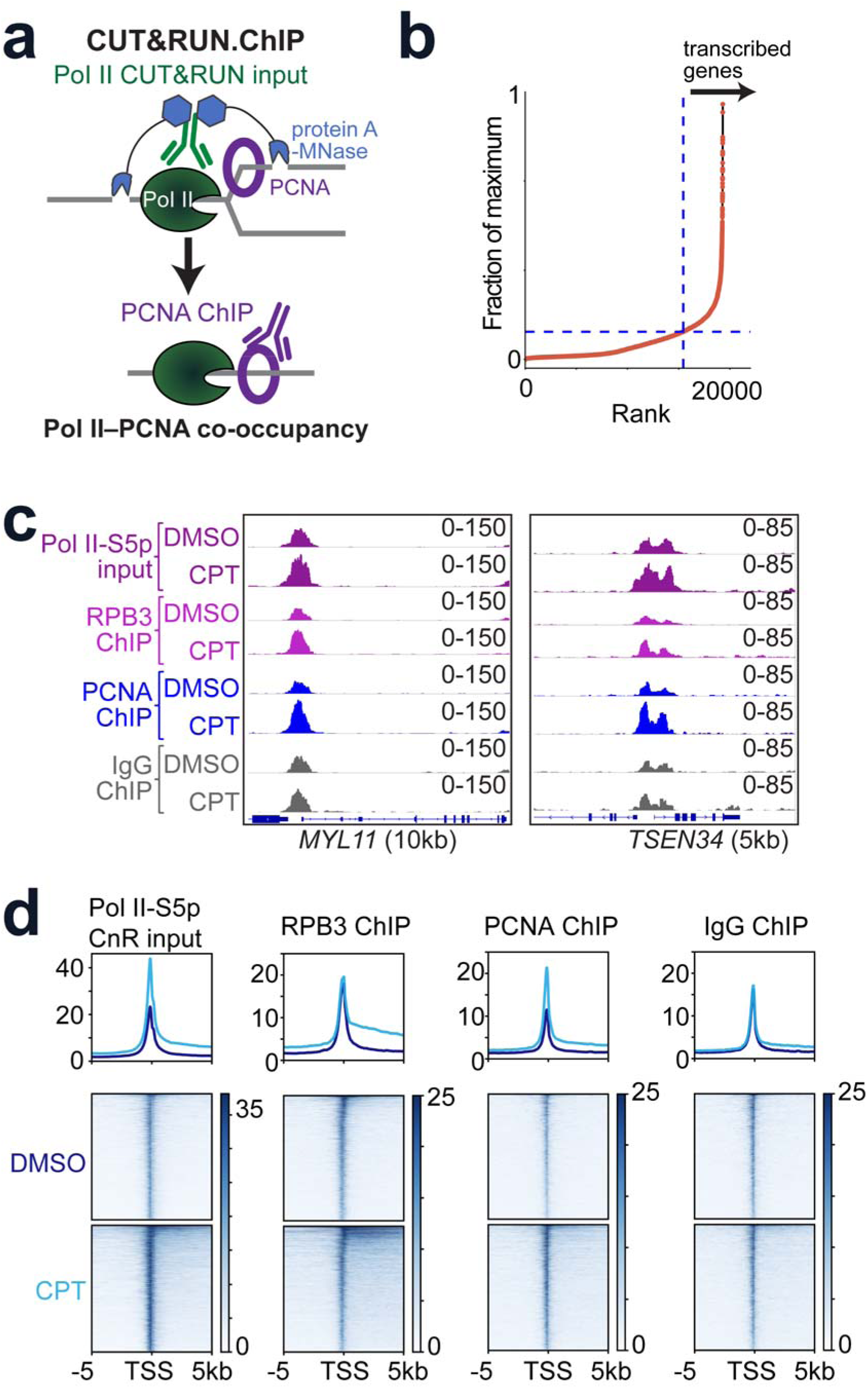
Pol II–PCNA CUT&RUN.ChIP for direct mapping of transcription-replication conflicts. **a,** Schematic of Pol II–PCNA CUT&RUN.ChIP. Antibody-tethered protein A–MNase selectively releases Pol II-bound native chromatin fragments, followed by native ChIP targeting PCNA to detect Pol II–PCNA co-occupancy. **b,** Ranking of protein-coding genes by normalized Pol II-Ser5p CUT&RUN input counts at promoters in GM12878 cells, expressed as a fraction of the maximum. Genes ranked in the top 20% (n = 3,859) were classified as transcribed genes. **c,** Pol II-Ser5p CUT&RUN input, RPB3 ChIP, PCNA ChIP and IgG ChIP tracks at the *MYL11* and *TSEN34* genes in GM12878 cells treated with DMSO or 5 μM camptothecin (CPT) for 1 hour. All ChIP reactions were performed on native chromatin fragments released by Pol II-Ser5p CUT&RUN input. Parelle RPB3 and IgG ChIP serve as positive and negative controls, respectively. **d,** Average profiles (top) and tornado heatmaps (bottom) of Pol II-Ser5p CUT&RUN input, RPB3 ChIP, PCNA ChIP and IgG ChIP signals centered on the transcription start sites (TSSs) of 3,859 transcribed protein-coding genes in DMSO- and CPT-treated GM12878 cells. Each row represents one gene.

Following CPT treatment, both Pol II-Ser5p CUT&RUN input and RPB3 ChIP signals increased at these promoters, as shown for *MYL11* and *TSEN34* (**Fig. 1c, d**), consistent with CPT-induced Pol II stalling^23^. Pol II–PCNA co-occupancy, measured by the PCNA ChIP signal on Pol II-Ser5p-bound chromatin fragments, increased markedly at these promoters, whereas IgG ChIP background remained unchanged (**Fig. 1c, d**). This increase in Pol II–PCNA co-occupancy is consistent with CPT-induced conflicts. These results demonstrate that Pol II–PCNA CUT&RUN.ChIP enables high-resolution mapping of transcription-replication conflicts.

### Replication-coupled histone genes do not accumulate conflicts upon CPT treatment

Given the exceptionally high transcriptional activity of replication-coupled histone genes during S phase^9^, we next used our CUT&RUN.ChIP data to examine whether these genes are particularly susceptible to transcription-replication conflicts. Unlike histone genes in some other organisms, human histone genes are clustered but not organized into tandem repeat arrays, allowing individual gene copies to be distinguished by sequence differences^24^. In GM12878 cells, Pol II-Ser5p CUT&RUN input signals were very high at histone gene promoters, yet PCNA was not enriched above IgG background on Pol II-Ser5p-bound chromatin, suggesting an absence of conflicts despite high transcriptional activity (**Fig. 2a**).

**Fig 2.**
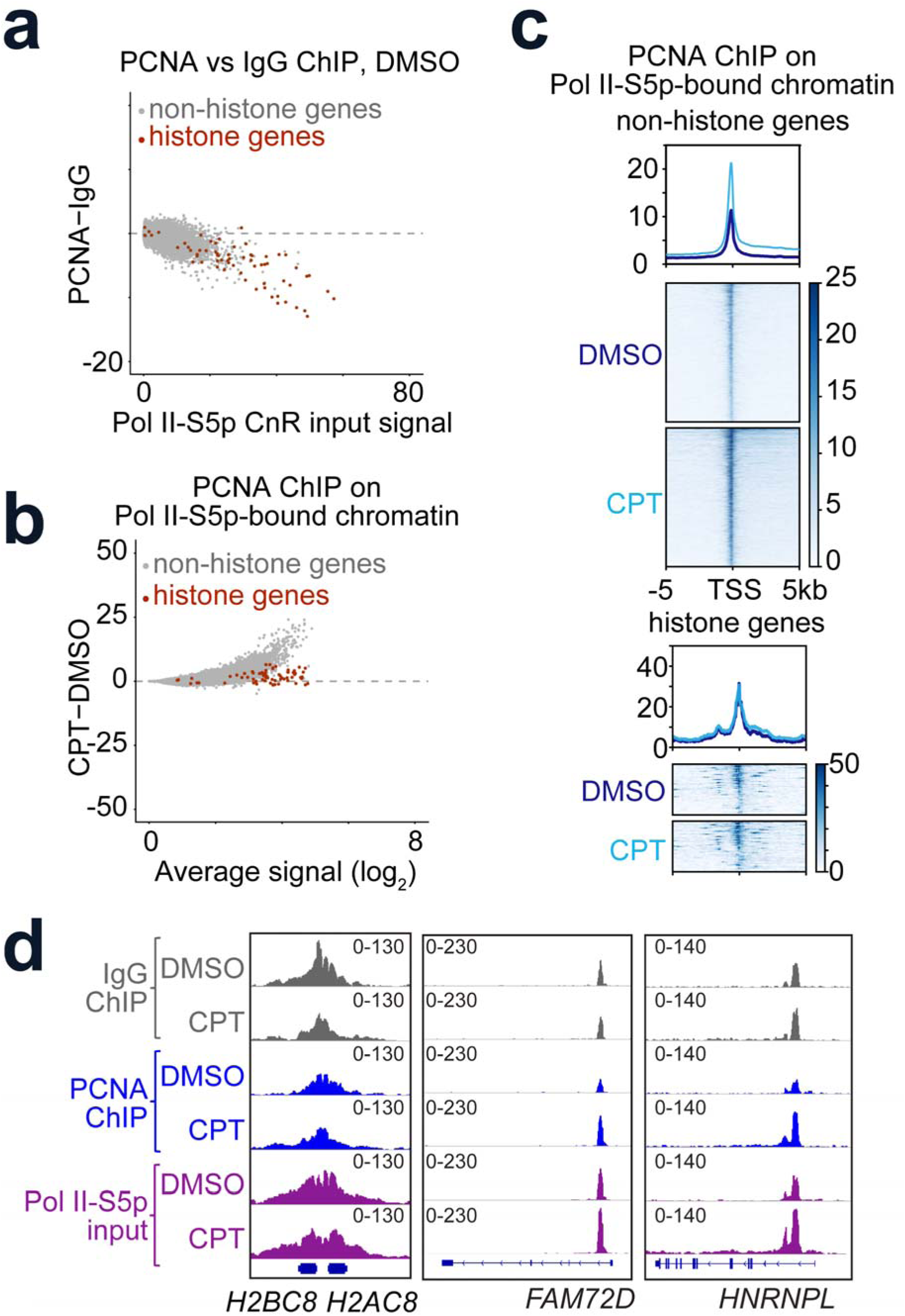
Replication-coupled histone genes do not accumulate conflicts upon CPT treatment. **a,** Scatter plot showing differences between normalized PCNA and IgG ChIP counts (PCNA − IgG) on Pol II-Ser5p-bound chromatin on the *y*-axis and normalized Pol II-Ser5p CUT&RUN input counts on the *x*-axis at protein-coding gene promoters in DMSO-treated GM12878 cells. **b,** Modified Bland–Altman plot showing normalized PCNA ChIP count differences on Pol II-Ser5p-bound chromatin between CPT- and DMSO-treated cells on the *y*-axis and their mean normalized counts on the log_2_-scaled *x*-axis. Replication-coupled histone genes are highlighted in red in a and b. **c**, Average profiles (top) and tornado heatmaps (bottom) of PCNA ChIP signals on Pol II-Ser5p-bound chromatin centered on the TSSs of transcribed protein-coding genes, separated into non-histone genes (n = 3,799) and histone genes (n = 60), in DMSO- and CPT-treated GM12878 cells. Transcribed genes were defined as in Fig. 1b. Each row represents one gene. **d,** Pol II-Ser5p CUT&RUN input, PCNA ChIP and IgG ChIP tracks. GM12878 cells were treated with DMSO or 5 μM CPT for 1 h.

Following CPT treatment, Pol II–PCNA co-occupancy, measured by PCNA ChIP signals on Pol II-Ser5p-bound chromatin, remained negligible at histone genes but increased markedly at many transcribed non-histone protein-coding genes (**Fig. 2b, c**). IgG background was unaffected (**Fig. S1a, b**). For example, PCNA ChIP signals remained unchanged at the histone gene *H2AC8* but increased at the highly transcribed genes *FAM72D* and *HNRNPL* (**Fig. 2d**), indicating that transcriptional activity alone cannot explain susceptibility to conflicts. Together, these results show that histone genes do not accumulate conflicts upon CPT treatment, whereas many other transcribed genes do.

### Replication-coupled histone genes replicate after transcription declines

Given previous findings that transcription-replication interactions occur predominantly in early-replicating regions^17^, we next analyzed replication timing using ENCODE Repli-seq profiles across six cell-cycle fractions of GM12878 cells^25^. The highly expressed *MYL11* and *HNRNPL* genes, which accumulated conflicts upon CPT treatment, replicated in early S phase (**Fig. S2a**). In contrast, histone genes throughout both the major histone cluster (HIST1) and minor cluster (HIST2) replicated in mid-S phase, whereas nearby genomic regions replicated in early S phase (**Fig. 3a; Fig. S2b**). Although both histone genes and their nearby genes were transcriptionally active, as revealed by Pol II occupancy, histone genes replicated later (**Fig. 3a; Fig. S2b**).

**Fig. 3.**
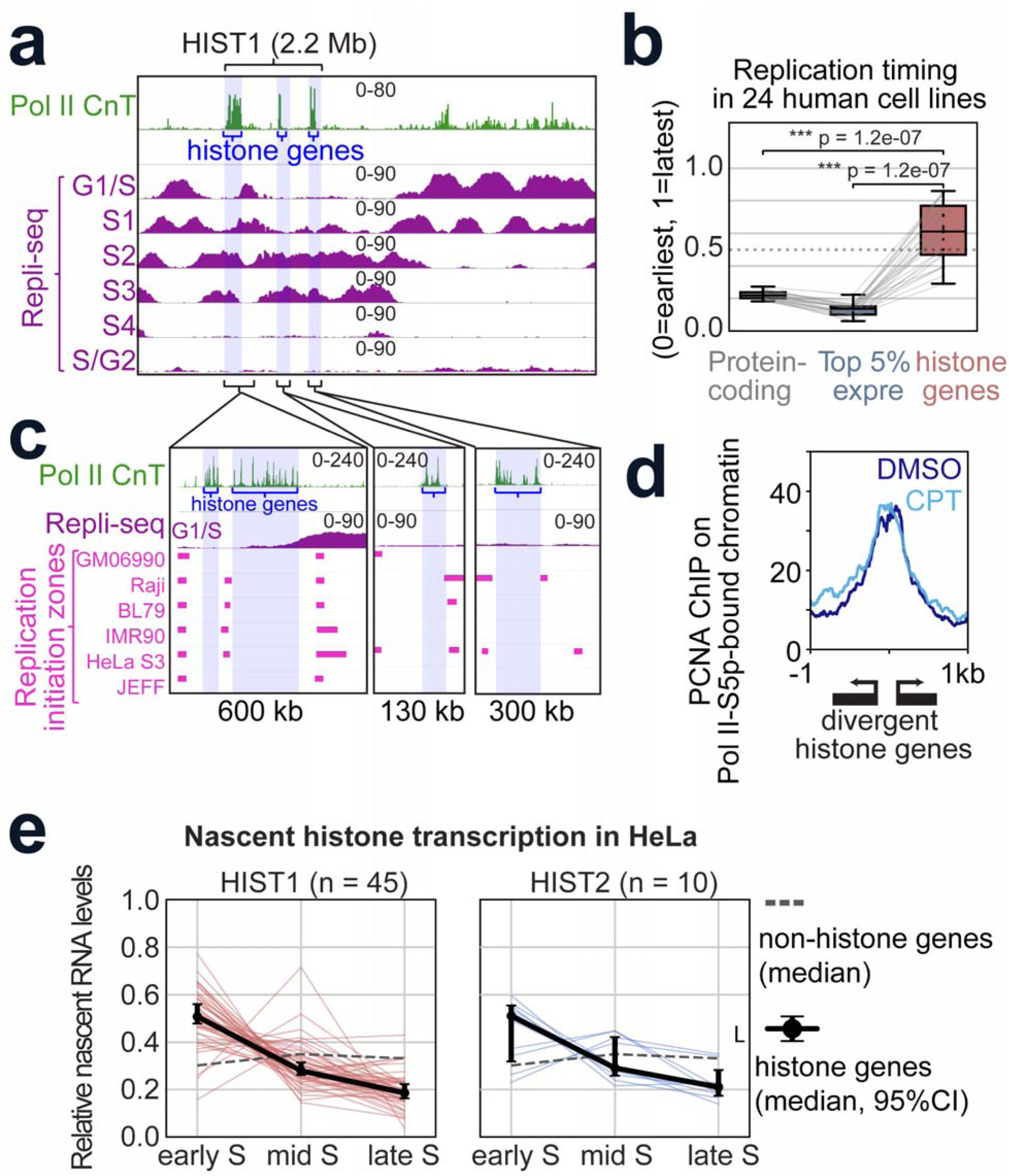
Replication-coupled histone genes replicate after transcription declines. **a,** Pol II CUT&Tag (CnT) track and ENCODE Repli-seq tracks^25^ across six cell-cycle fractions of GM12878 cells in the 10.8-Mb region (hg19; chr6:23,123,059–33,878,862) encompassing HIST1. Shaded regions indicate histone gene subclusters. **b,** Replication timing of all protein-coding genes, the top 5% of non-histone protein-coding genes by expression level (transcripts per million, TPM) and replication-coupled histone genes across 24 human cell lines. Replication Timing (RT) scores range from 0 (earliest) to 1 (latest) and reflect the cumulative fraction of the genome replicated such that 0.5 is where half of the genome has replicated (gray dashed line). Each point is the median gene set RT in one cell line and gray lines connect values from the same cell line. **c,** Enlarged views of the HIST1 subclusters indicated in a, showing Pol II CnT tracks, G1/S Repli-seq tracks from GM12878 cells^25^ and published replication initiation zones identified by OK-seq in six human cell lines^31^. **d,** Average profiles of PCNA ChIP signals on Pol II-Ser5p-bound chromatin centered on the promoters of 9 divergently transcribed histone gene pairs within HIST1 in GM12878 cells treated with DMSO or 5 μM CPT for 1 hour. **e,** Nascent transcription of replication-coupled histone genes within HIST1 (n = 45) and HIST2 (n = 10) in early, mid and late S phase, based on published nascent RNA-seq data (GSE92250)^37^. Each line represents one gene. Relative nascent RNA levels were calculated for each gene by dividing TPM in each phase by the sum of TPM across all three phases. The bold black line is the median across histone genes within each cluster with 95% bootstrap confidence intervals. The gray dashed line is the median for all other expressed genes (n = 13,230).

To determine whether histone genes replicate in mid-S phase across diverse cellular contexts, we analyzed ENCODE Repli-seq datasets from 24 human cell lines^25–28^ and found that histone genes replicated predominantly in mid-S phase (**Fig. 3b**). In contrast, highly expressed non-histone protein-coding genes, ranked in the top 5% by expression levels based on ENCODE RNA-seq data^26^, replicated predominantly in early S phase, consistent with previous findings that highly expressed genes tend to replicate early^25,29,30^. Histone genes within both HIST1 and HIST2 replicated later than these highly expressed genes in all 24 cell lines (**Fig. S2c**).

To examine where replication forks traversing histone genes in mid-S phase originate, we analyzed published replication initiation zones identified by Okazaki fragment sequencing (OK-seq) in six human cell lines^31^. Histone genes within human HIST1 are organized into three subclusters separated by non-histone genes^32,33^. The largest subcluster within HIST1 replicated in mid-S phase despite being immediately adjacent to early-firing replication initiation zones (**Fig. 3c**). No replication initiation zones were detected at histone genes within HIST1, but all three histone gene subclusters were flanked by initiation zones, suggesting that histone genes are replicated by forks originating in adjacent regions. When these forks traverse divergently transcribed histone gene pairs within HIST1, they must replicate one gene in each pair in the opposite direction to transcription. Highly transcribed genes, such as rRNA genes, are preferentially replicated in the same direction as transcription to avoid head-on conflicts^34,35^; we therefore examined whether conflicts occurred at these gene pairs. Pol II–PCNA co-occupancy at the promoters of these gene pairs remained at background levels upon CPT treatment (**Fig. 3d**), suggesting that the lack of conflict accumulation at histone genes cannot be explained by co-directional transcription and replication.

A previous study showed that transcription preceded replication at histone genes within HIST1, whereas replication preceded transcription at most non-histone genes within and flanking HIST1^36^. To examine the temporal relationship between transcription and replication at histone genes more broadly, we analyzed published nascent RNA-seq^37^ and ENCODE Repli-seq^25^ data across S phase in HeLa cells. We first compared the replication timing of histone genes with that of non-histone genes matched for transcription levels, for transcription timing, or for both. Histone genes replicated significantly later than all three matched gene groups (**Fig. S2d**). Conversely, histone genes were transcribed significantly earlier than non-histone genes (**Fig. S2e**). Our analysis further revealed that histone gene transcription at both HIST1 and HIST2 generally peaks in early S phase and declined by the time these genes replicate in mid-S (**Fig. 3e**). Together, these findings suggest that DNA replication after transcription declines may avoid conflicts at replication-coupled histone genes.

### ATR specifically occupies histone genes independently of single-stranded DNA

ATR kinase, a master regulator of the replication stress response and the DNA damage response^38^, accumulates at histone locus bodies (HLBs), which self-organize at replication-coupled histone genes^7^, despite the absence of local enrichment of replication stress or DNA damage markers^12^. ATR is canonically recruited through ATRIP to RPA-coated single-stranded DNA (ssDNA)^10,11^, but neither RPA nor ATRIP is strongly enriched at HLBs^12^. CUT&Tag profiling of ATR in GM12878 cells reveals that histone genes exhibited the highest ATR chromatin occupancy among all protein-coding genes (**Fig. 4a**). ATR specifically occupies transcribed histone genes bound by Pol II, but not non-transcribed histone genes or nearby transcribed non-histone genes (**Fig. 4b, c**).

**Fig. 4.**
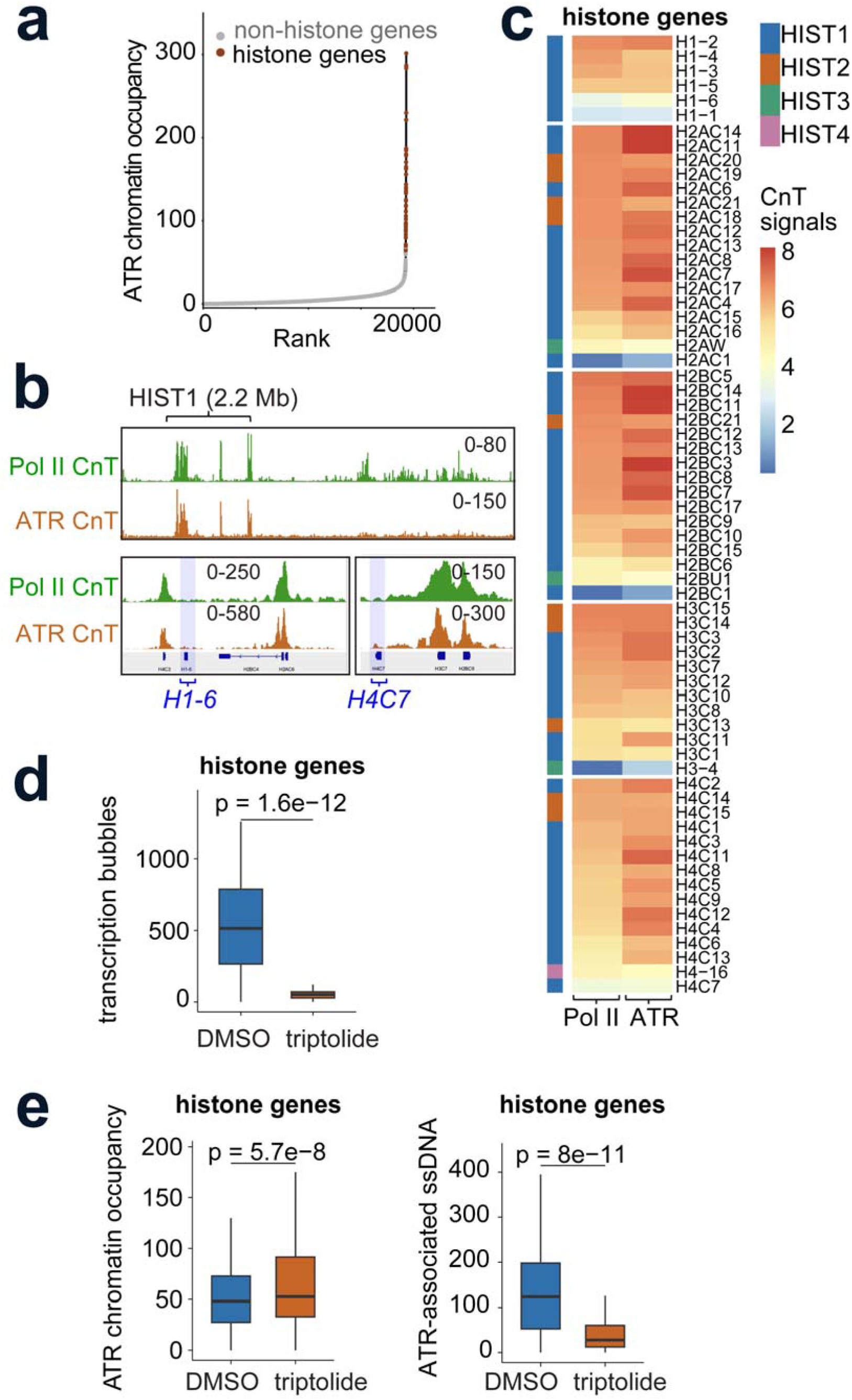
ATR occupies histone genes independently of single-stranded DNA. **a,** Ranking of protein-coding genes by ATR chromatin occupancy in GM12878 cells, quantified by normalized ATR CUT&Tag counts. Replication-coupled histone genes are highlighted in red. **b,** Pol II and ATR CUT&Tag tracks across the region encompassing HIST1 and at representative histone genes. Shaded regions indicate the non-transcribed histone genes *H1-6* and *H4C7*. **c,** Heatmap of normalized Pol II and ATR CUT&Tag counts at replication-coupled histone genes grouped by histone type. Each row represents one gene, with the corresponding histone gene cluster indicated on the left. **d,** Normalized counts from Pol II-targeted KAS-CUT&Tag IP libraries at replication-coupled histone genes in GM12878 cells treated with DMSO or 10 μM triptolide for 1 hour. **e,** Normalized counts from ATR-targeted KAS-CUT&Tag total and IP libraries at replication-coupled histone genes under the same conditions as in d, representing ATR chromatin occupancy and ATR-associated ssDNA, respectively. In d and e, center lines indicate medians; boxes, interquartile ranges (IQRs); whiskers, values within 1.5 × IQR. Outliers are not shown. *P* values were calculated using two-sided paired Wilcoxon signed-rank tests and adjusted using the Benjamini–Hochberg method.

We previously developed Pol II-targeted KAS-CUT&Tag to directly map transcription bubbles and found that transcription bubble enrichment is highest at replication-coupled histone genes in GM12878 cells^20^. KAS-CUT&Tag combines chemical labeling of ssDNA with CUT&Tag, whereby CUT&Tag tagments protein-associated DNA, and fragments containing labeled ssDNA are biotinylated via click chemistry and selectively immunoprecipitated (IP)^20^. Thus, the total library—which omits the IP step—profiles ATR occupancy on chromatin, whereas the IP library profiles ATR occupancy on ssDNA-containing chromatin. We performed ATR-targeted KAS-CUT&Tag to determine whether ATR associates with ssDNA arising from transcription bubbles in GM12878 cells. Consistent with CUT&Tag results, we observed strong ATR KAS-CUT&Tag total signals at histone genes. We also detected IP spikes at some histone genes, which could arise from ssDNA exposed by abundant transcription bubbles (**Fig. S3**). If ATR occupancy depends on this ssDNA, reducing ssDNA abundance should diminish ATR occupancy. To test this, we treated GM12878 cells with triptolide for 1 hour to block transcription initiation. As expected, Pol II-targeted KAS-CUT&Tag revealed a strong reduction in transcription bubbles at histone genes (**Fig. 4d; Fig. S3**). However, ATR chromatin occupancy at histone genes was not reduced (**Fig. 4e; Fig. S3**). Together, these results suggest that ATR occupies histone genes independently of ssDNA, in contrast to its canonical ssDNA-dependent recruitment in response to replication stress.

### Histone genes do not accumulate conflicts despite prolonged coactivator retention

Histone gene replication after histone gene transcription declines raises the question of whether this decline is required to prevent transcription-replication conflicts. The transcriptional coactivator MED1, a subunit of the Mediator complex, accumulates at HLBs at the G1/S transition and disperses in mid-S phase^12^, consistent with our finding that histone gene transcription peaks in early S phase and declines in mid-S phase. ATR has been shown to promote MED1 dispersal in mid-S phase and downregulate histone gene expression^12^. Similarly, our S-phase-resolved imaging showed that from early to mid-S phase, ATR localization at NPAT-marked HLBs increased (37% to 58% of nuclei; **Fig. 5a, b**), whereas MED1 localization at HLBs decreased (66% to 35% of nuclei; **Fig. 5b, c**). Both changes coincided with the decline in histone gene transcription. Treatment of GM12878 cells with the ATR inhibitor AZD6738 (ATRi) for 2 hours significantly increased MED1 retention at HLBs in mid-S phase (35% to 69% of nuclei), with no significant change in early S phase (66% versus 69%; **Fig. 5d; Fig. S4a**). Prolonged MED1 retention together with previously reported histone gene overexpression upon ATR inhibition^12^, suggests that high histone gene transcription may persist into mid-S phase, when these genes normally replicate. We therefore examined whether 2 hours of ATR inhibition induces conflicts at histone genes using Pol II–PCNA CUT&RUN.ChIP. We found that Pol II–PCNA co-occupancy at histone genes did not increase despite a significant increase in Pol II-Ser5p occupancy (**Fig. 5e, f; FigS4b).** Together, these findings suggest that histone genes do not accumulate conflicts despite prolonged MED1 retention at HLBs into the mid-S phase.

**Fig. 5.**
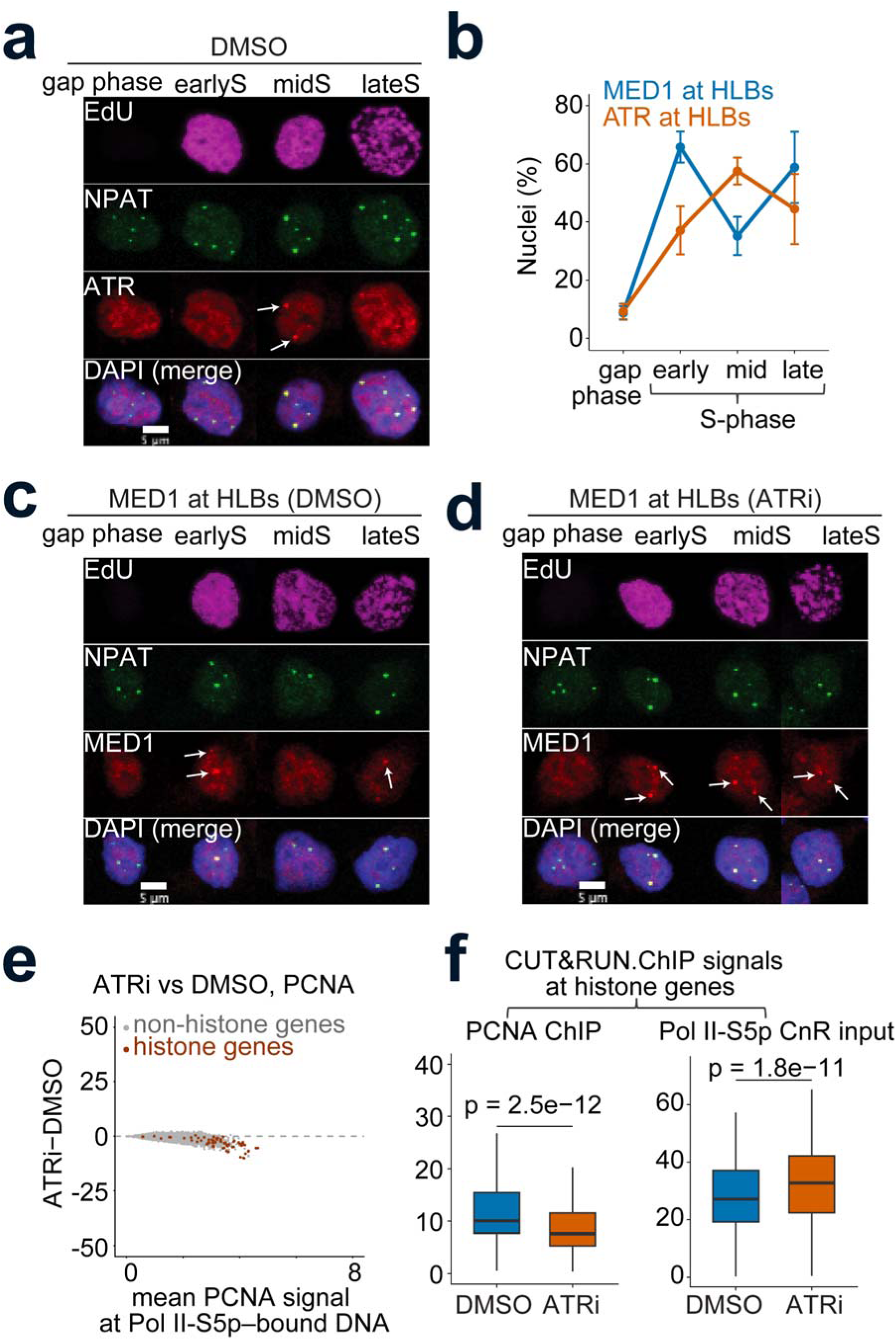
Histone genes do not accumulate conflicts despite prolonged MED1 retention. **a, c, d,** Immunostaining of GM12878 cells for NPAT (green, HLB marker) and ATR (a) or MED1 (c, d) (red), with EdU detected by click chemistry (magenta) and DNA stained with DAPI (blue). Cells were treated with DMSO (a, c) or the ATR inhibitor AZD6738 (ATRi; 5 μM, 2 h) (d). Arrows indicate ATR or MED1 localization at NPAT-marked HLBs. Identical minimum and maximum intensity settings were applied to all images within each channel for each condition. Scale bars, 5 μm. **b,** Percentage of DMSO-treated GM12878 nuclei with at least one ATR–NPAT or MED1–NPAT colocalized focus at each cell-cycle stage. EdU staining patterns distinguished early, mid- and late S phase, whereas EdU-negative interphase nuclei were classified as gap-phase nuclei. Error bars indicate the standard error of the mean. Numbers of nuclei analyzed in gap phase, early, mid- and late S phase, respectively: ATR, 119, 35, 113 and 18; MED1, 149, 79, 54 and 17. **e,** Modified Bland–Altman plot showing normalized PCNA ChIP count differences on Pol II-Ser5p-bound chromatin between ATRi- and DMSO-treated GM12878 cells on the *y*-axis and their mean normalized counts on the log_2_-scaled *x*-axis. Replication-coupled histone genes are highlighted in red. **f,** Normalized counts for PCNA ChIP on Pol II-Ser5p-bound chromatin and Pol II-Ser5p CUT&RUN input at replication-coupled histone genes in DMSO- and ATRi-treated cells. Center lines indicate medians; boxes, interquartile ranges. Outliers are not shown. *P* values were calculated using two-sided paired Wilcoxon signed-rank tests without adjustment for multiple comparisons.

## Discussion

Replication-coupled histone genes are transcribed at high levels specifically during S phase, yet show no transcription-replication conflicts in unperturbed human cells. Histone genes do not accumulate conflicts upon topoisomerase I inhibition, whereas other highly transcribed genes do. Transcription of histone genes peaks in early S phase and declines by the time these genes replicate in mid-S phase. Even when ATR inhibition causes histone gene overexpression^12^, prolongs retention of the transcriptional coactivator MED1 into mid-S phase and increases Pol II-Ser5p occupancy, histone genes still lack conflicts. These results suggest that replication-coupled histone genes may avoid conflicts by delaying replication until after transcription declines.

Newly synthesized histones are required throughout S phase for efficient replication fork progression and chromatin assembly on nascent DNA^4^. Histone gene transcription begins at the restriction point and increases sharply at the G1/S transition, and histone mRNAs remain abundant throughout S phase^9,39^. High transcriptional activity in early S phase may therefore establish a pool of histone mRNAs to sustain histone synthesis as transcription declines^40^. By replicating in mid-S phase, histone genes may avoid conflicts that could impede local DNA replication or cause DNA damage. Whether replication timing at histone genes is established independently of transcription or depends on transcriptional decline remains to be determined.

Transcription has been shown to influence replication timing by suppressing replication initiation within transcribed regions^41,42^, consistent with our finding that no replication initiation zones were detected at histone genes within HIST1. However, all three histone gene subclusters within HIST1 are flanked by replication initiation zones. The largest subcluster replicates in mid-S phase despite being immediately adjacent to early-firing initiation zones. Replication forks originating from these early-firing initiation zones may traverse histone genes only after transcription has declined in mid-S phase. Alternatively, histone genes may be replicated by forks originating from neighboring initiation zones that fire in mid-S phase.

ATR is a master regulator of the cellular response to replication stress and DNA damage and is recruited via ATRIP to RPA-coated ssDNA at stalled replication forks or resected DNA double-strand breaks^10,11,38,43^. Yet ATR accumulates at HLBs in unperturbed cells without local enrichment of RPA, ATRIP, or markers of replication stress or DNA damage^12^. We confirmed that ATR specifically occupies histone genes independently of ssDNA. ATR accumulation at HLBs coincides with MED1 dispersal and declining histone gene transcription in mid-S phase, when these genes normally replicate. These observations, together with prolonged MED1 retention and histone gene overexpression^12^ upon ATR inhibition suggest a model in which ATR localizes to histone genes to downregulate transcription in preparation for replication during S phase. However, the lack of conflicts following ATR inhibition may result from delayed replication of histone genes in response to prolonged transcription, thereby maintaining temporal separation of transcription and replication. Persistent transcription has been shown to delay completion of replication at transcription start sites^30^. Alternatively, ATR inhibition may delay replication of histone genes independently of transcription, as ATR inhibition has been shown to disrupt replication initiation and slow replication fork progression^44,45^. Examining transcriptional activity and replication dynamics across S phase following ATR inhibition could help distinguish these possibilities. ATR inhibition has been shown to induce nucleus-wide DNA damage signaling that can be suppressed by reducing linker histone expression^12^. The lack of conflict accumulation at histone genes upon ATR inhibition suggests that DNA damage signaling may arise from histone overexpression rather than conflicts at histone genes.

## Methods

### Human cell culture

GM12878 cells (Coriell Institute) were cultured at 37 °C with 5% CO₂ in RPMI-1640 supplemented with 2 mM L-glutamine (Gibco, 11875093) and 15% FBS according to supplier recommendations. Cells were treated with triptolide (10 μM; Selleckchem, S3604) for 1 hour, camptothecin (5 μM; Sigma-Aldrich, C9911-100MG) for 1 hour, or the ATR inhibitor AZD6738 (5 μM; Selleckchem, S7693) for 2 hours, with DMSO (1:1,000, v/v) as the vehicle control.

### Antibodies

Primary antibodies were Pol II (Mouse monoclonal, Sigma-Aldrich, 05-952-I); Pol II-Ser5p (Rabbit monoclonal, Cell Signaling Technology, 13523S); ATR (Rabbit polyclonal, Cell Signaling Technology, 2853S); ATR (Rabbit monoclonal, Cell Signaling Technology, 13934T); MED1 (Rabbit polyclonal, Abcam, ab64965); NPAT (rabbit polyclonal, Invitrogen, PA565419) and NPAT (Mouse monoclonal, Abcam, ab307837); RPB3 (Rabbit polyclonal, Bethyl Laboratories, A303-771A); PCNA (Rabbit monoclonal, Cell Signaling Technology, 13110S). Secondary antibodies were guinea pig anti-rabbit IgG H&L (Antibodies Online, ABIN101961); rabbit anti-mouse IgG H&L (Abcam, ab46540); Alexa Fluor 488 AffiniPure Fab Fragment Goat Anti-Mouse IgG (Jackson ImmunoResearch, 115-547-003) and Rhodamine Red-X (RRX) AffiniPure Fab Fragment Goat Anti-Rabbit IgG (Jackson ImmunoResearch, 111-297-003).

### Immunofluorescence staining

GM12878 cells were processed for immunofluorescence staining as follows. For 5-Ethynyl-2′-deoxyuridine (EdU) labeling, cells were incubated with 10 μM EdU in growth medium for 15 min before collection. A total of 500,000 cells were pelleted, resuspended in 500 μl of 4% formaldehyde in 1× PBS (Thermo Scientific, 28906) and fixed on ice for 5 min. Fixation was quenched by adding 25 μl of 2.5 M glycine, and cells were collected by centrifugation. The cell pellet was resuspended in 1 ml of PBST (1× PBS, 0.1% Triton X-100), collected by centrifugation and resuspended in 1 ml of 1× PBS. An aliquot of 100 μl of the cell suspension (approximately 50,000 cells) was deposited onto each glass slide using a Cytospin 4 centrifuge (Thermo), followed by immediate washing in 1× PBS in a Coplin jar. Cells were then blocked for 30 min at room temperature in 100 μl of wash blocking buffer (20 mM HEPES, pH 7.5, 150 mM NaCl, 0.5 mM spermidine, 0.1% Triton X-100, one EDTA-free protease inhibitor tablet per 50 ml (Sigma-Aldrich, 05056489001), 0.5% bovine serum albumin (Sigma-Aldrich, A7906) and 0.5% casein (Sigma-Aldrich, C7078)). Primary antibodies against MED1 (rabbit, Abcam, ab64965) or ATR (rabbit, Cell Signaling Technology, 2853S), together with an antibody against NPAT (mouse, Abcam, ab307837), were diluted 1:200 in antibody blocking buffer (wash blocking buffer supplemented with 2 mM EDTA). The diluted antibodies were pre-incubated for 30 minutes at 4 °C. Following blocking, 20 μl of the primary antibody dilution was applied to each slide, followed by overnight incubation at 4 °C in a humid chamber. The next day, slides were washed in 1× PBS in a Coplin jar and blocked again for 30 minutes at room temperature in the same wash blocking buffer. Secondary antibodies (anti-rabbit Rhodamine and anti-mouse Fab-Alexa Fluor 488) were diluted 1:500 in wash blocking buffer and pre-incubated for 30 minutes at 4 °C. Each slide received 20 μl of the secondary antibody dilution and was incubated for 1 hour at 4 °C. Slides were subsequently washed in 1× PBS, and EdU was detected using the Invitrogen Click-iT Plus EdU Cell Proliferation Kit with Alexa Fluor 647 dye (Fisher Scientific, C10640) according to the manufacturer’s instructions. The click reaction was performed for 1 hour at room temperature in the dark, followed by two washes in 1× PBS. Nuclear DNA was counterstained with 1× DAPI for 5 minutes at room temperature. Following a final wash in 1× PBS, slides were mounted in 80% glycerol, coverslipped and sealed with nail polish before imaging.

### Fluorescence image acquisition and analysis

Images of GM12878 cells were acquired as *Z*-stacks using a Leica Stellaris 8 scanning confocal microscope equipped with a 63×/1.4 numerical aperture HC PL APO CS2 oil-immersion objective. Excitation wavelengths of 405, 495, 571 and 649 nm were used for DAPI, Alexa Fluor 488, Rhodamine and Alexa Fluor 647, respectively, with corresponding detection ranges of 429–502 nm, 503–567 nm, 579–646 nm and 654–783 nm, respectively. Images were analyzed using Imaris software v11.0.1 for cell segmentation, detection of MED1, ATR and NPAT foci, and quantification of the numbers of MED1–NPAT and ATR–NPAT colocalized foci per cell. Colocalized foci were defined as MED1 or ATR foci with NPAT mean intensity greater than 30. EdU staining patterns were used to classify cells as early, mid, or late S phase, whereas EdU-negative interphase cells were classified as gap phase cells. Pseudo-colored maximum-intensity projections were generated from *Z*-stacks. For image display, the same minimum and maximum intensity settings were applied to all images within each condition and channel, and images were composited in Fiji software. Images exported from Fiji were assembled into the final figures using Adobe Illustrator.

### CUT&RUN.CHIP

CUT&RUN.ChIP was performed as described previously^18,19^, with modifications. For each experiment, 2 × 10^6^ GM12878 cells (500,000 cells per reaction for one CUT&RUN input and three ChIP reactions) were pelleted by centrifugation and resuspended in wash buffer (20 mM HEPES (pH 7.5), 150 mM NaCl, 0.5 mM spermidine and one EDTA-free protease inhibitor tablet per 50 ml (Sigma-Aldrich, 05056489001)). ConA-coated magnetic beads (Bangs Laboratories, BP531) were prewashed and activated in beads binding buffer (20 mM HEPES pH 7.9, 10 mM KCl, 1 mM CaCl_2_ and 1 mM MnCl_2_), The cell suspension was then incubated with activated ConA-coated magnetic beads (50 μl per sample) for 10 minutes at room temperature to allow bead binding. Following this, the supernatant was removed, and the beads were resuspended in 250 µL of antibody buffer (wash buffer containing 0.01% digitonin and 2 mM EDTA). Primary antibody against Pol II-Ser5p (Cell Signaling Technology, 13523S) was added at a 1:10 dilution, and samples were incubated overnight at 4 °C. The next day, the samples were washed twice with 1mL of dig wash buffer (wash buffer + 0.01% digitonin). samples were then incubated for 10 minutes at room temperature in 250 μl of dig wash buffer containing Protein A–MNase (pA–MN, prepared in-house) at a 1:130 dilution, followed by four additional washes with 1 ml of dig wash buffer. MNase digestion was initiated by resuspending the ConA beads in 500 µl of dig wash buffer containing 2 mM CaCl₂ and incubating for 2 hours at 4 °C. To stop digestion, 500 µl of stop buffer supplemented with Pol II CTD repeat YSPTSPS phospho-Ser5 peptide (Abcam, ab18488; final concentration, 20 µg/ml) was added directly to the samples. Samples were then incubated for 20 min at 37 °C and centrifuged for 5 minutes at 16,000g and 4 °C. The 1 ml of supernatant containing released Pol II-Ser5p-bound native chromatin fragments was collected on a magnetic stand and divided into four 250-µl aliquots. One aliquot was kept at 4 °C as the Pol II-Ser5p CUT&RUN input, and the remaining aliquots were used for ChIP. Rabbit monoclonal IgG isotype-control (Abcam, ab172730), anti-PCNA (Cell Signaling Technology, 13110S) or anti-RPB3 (Bethyl Laboratories, A303-771A) antibody was added to the corresponding ChIP aliquot at a final dilution of 1:100, and samples were incubated overnight at 4 °C. Protein A Dynabeads (Invitrogen, 10002D) were equilibrated in Tween wash buffer (wash buffer supplemented with 0.05% Tween-20 (Sigma, P7949)). Each ChIP sample received 20 µl of equilibrated Dynabeads and was incubated for 30 minutes at 4 °C. After one wash with 500 µl of Tween wash buffer, beads were resuspended in 5 µl of release solution (10 mM TAPS, 0.1% SDS and Thermolabile Proteinase K at a 1:10 dilution (New England Biolabs, P8111S)). Samples were incubated in a thermocycler with a heated lid for 1 hour at 37 °C and then for 1 h at 58 °C. SDS was quenched by the addition of 4 µl of 1.5% Triton X-100 and 24 μl of H_2_O. DNA from the input and ChIP samples was purified using the DNA Clean & Concentrator-5 Kit (Zymo Research, D4014), eluted in 10 µl of elution buffer according to the manufacturer’s instructions and used for library preparation as described previously^46^. A step-by-step protocol is available through the Gene Expression Omnibus under accession number GSE317877^20^.

### CUT&Tag

We performed CUT&Tag based on the CUT&Tag-direct protocol^47,48^ with slight modifications. A total of 30,000 cells were pelleted and gently resuspended in wash buffer (20 mM HEPES pH 7.5, 150 mM NaCl, 0.5 mM spermidine, 0.05% Triton X-100, one EDTA-free protease inhibitor tablet per 50mL (Sigma-Aldrich, 05056489001)). ConA-coated magnetic beads (5 μl per sample; Bangs Laboratories, BP531) were pre-washed and activated in beads binding buffer (20 mM HEPES pH 7.9, 10 mM KCl, 1 mM CaCl_2_, 1 mM MnCl_2_), then added to the cell suspension and incubated at room temperature for 10 minutes. Bead-bound cells were transferred to 20 μl of antibody binding buffer (wash buffer + 2 mM EDTA), split into 0.5 ml tubes, and incubated overnight at 4 °C with primary antibody against ATR (Cell Signaling Technology, 13934T) or Pol II (Sigma-Aldrich, 05-952-I) at a final dilution of 1:10. The next day, unbound primary antibody was removed by washing with 200 μl of wash buffer, and bead-bound cells were subsequently incubated in 30 μl of wash buffer containing secondary antibody at a 1:15 dilution for 1 hour at 4 °C. Following another wash with 200 μl of wash buffer, beads were resuspended in 20 μl of 300-wash buffer (wash buffer + 150 mM NaCl) containing protein A/G–Tn5 (pAG–Tn5; 1:10 dilution; EpiCypher, 15-1117) and incubated for 1 hour at 4 °C. After removing unbound pAG–Tn5 by washing with 200 μl of 300-wash buffer, tagmentation was initiated by resuspending beads in 50 μl of 300-tagmentation buffer (300-wash buffer containing 10 mM MgCl_2_) and incubating for 1 hour at 37 °C. Following tagmentation, beads were washed with 100 μl of TAPS buffer (10 mM TAPS, 0.2 mM EDTA) and resuspended in 5 μl of release solution (10 mM TAPS, 0.1% SDS, and 1:10 Thermolabile Proteinase K; New England Biolabs, P8111S). To release the tagmented DNA fragments, samples were incubated in a thermocycler with a heated lid for 1 hour at 37 °C, followed by 1 hour at 58 °C. SDS was quenched by the addition of 4 µl of 1.5% Triton X-100 and 24 µl of H₂O. For library amplification, 33 µl of the released DNA was combined with 22 µl of PCR mix containing 2 µl each of 10 µM barcoded i5 and i7 primers (IDT), 10 µl of 5× HiFi buffer, 1.5 µl of 10 mM dNTPs, 1 µl of KAPA HiFi polymerase and 5.5 µl of H₂O (Roche, 07958846001), for a final reaction volume of 55 µl. PCR cycling conditions were: 58 °C for 5 minutes; 72 °C for 5 minutes; 98 °C for 30 seconds; followed by 12 cycles of 98 °C for 10 seconds and 60 °C for 10 seconds; then 72 °C for 1 minutes and hold at 12 °C. Libraries were purified using HighPrep paramagnetic beads (MagBio, AC-60500) at a 1.3:1 bead-to-sample volume ratio.

### KAS-CUT&Tag

KAS-CUT&Tag was performed as previously described^20,49^. A total of 50,000 cells were pelleted and gently resuspended in antibody binding buffer (20 mM HEPES pH 7.5, 150 mM NaCl, 0.5 mM spermidine, 0.05% Triton X-100, 2 mM EDTA, and EDTA-free protease inhibitor tablet). 5 μl of ConA-coated magnetic beads (Bangs Laboratories, BP531) were washed and activated in beads binding buffer (20 mM HEPES pH 7.9, 10 mM KCl, 1 mM CaCl_2,_ 1 mM MnCl_2_), then added to the cell suspension and incubated for 10 minutes at room temperature. After binding, bead-bound cells were resuspended in 200 µl of fresh antibody binding buffer in 0.5 ml low-binding tubes. The buffer was removed, cells were incubated in 100 µl of 1× PBS containing 10 mM N_3_-kethoxal (ApexBio, A8793) for 10 minutes at 37 °C. Cells were then washed twice in 200 μl of DPBS and, for Pol II KAS-CUT&Tag profiling fixed in 20 μl of 0.1% formaldehyde (Thermo Scientific, 28906) for 1 minute. Cells were subsequently rinsed in 100 μl of antibody binding buffer and incubated overnight at 4 °C in 20 μl of antibody binding buffer with primary antibody against Pol II (Sigma-Aldrich, 05-952-I), or ATR (Cell Signaling Technology, 13934T) at a final dilution of 1:10. The next day, unbound primary antibody was removed by washing with 200 μl of wash buffer (20 mM HEPES pH 7.5, 150 mM NaCl, 0.5 mM spermidine, 0.05% Triton X-100 and one EDTA-free protease inhibitor tablet per 50 ml (Sigma-Aldrich, 05056489001)). Bead-bound cells were then incubated for 1 hour at 4 °C in 30 μl of wash buffer containing secondary antibody at a 1:15 dilution. After washing by 200 μl of wash buffer, beads were resuspended in 20 μl of 300-wash buffer (wash buffer + 50 mM NaCl) containing pAG-Tn5 transposase (1:10 dilution; EpiCypher, 15-1117) and incubated at 4 °C for 1 hour. Excess pAG–Tn5 was removed by washing twice with 200 µl of 300-wash buffer. Pol II KAS-CUT&Tag samples were tagmented in 50 µl of CUTAC–DMF tagmentation buffer (20% N,N-dimethylformamide (Sigma-Aldrich, D8654), 10 mM TAPS PH8.5, 0.05% Triton X-100, 5 mM MgCl_2_). To minimize accessibility artifacts, ATR KAS-CUT&Tag samples were tagmented in 50 µl of 300-tagmentation buffer (300-wash buffer containing 10 mM MgCl_2_). Tagmentation was performed for 1 hour at 37 °C. Beads were then washed with 200 μl of TAPS buffer (10 mM TAPS, 0.2 mM EDTA) and resuspended in 5 μl of release solution (10 mM TAPS, 0.1% SDS, and 1:10 Thermolabile Proteinase K (New England Biolabs, P8111S). Samples were incubated at 37 °C for 1 hour, followed by 58 °C for 1 hour in a thermocycler with a heated lid. SDS was quenched by the addition of 4 μl of 1.5% Triton X-100 and 24 μl of H_2_O. DNA was purified using the DNA Clean & Concentrator-5 Kit (Zymo Research, D4014) and eluted in 10 μl of 25 mM K_3_BO_3_ (pH 7.0). For biotinylation, the 10 μl of DNA eluate was mixed with 34.5 μl of 25 mM K_3_BO_3_ (pH 7.0), 5 μl of 10× PBS, and 2.5 μl of 20 mM DBCO-PEG₄-Biotin (Sigma, 760749), and incubated at 37 °C for 1.5 hours. Biotinylated DNA was purified again with the Zymo kit and eluted in 55 μl of 25 mM K_3_BO_3_ (pH 7.0). A 5-μl aliquot of biotinylated DNA was retained as the KAS-CUT&Tag total sample, and the remaining 50 μl was used to generate the KAS-CUT&Tag IP sample by streptavidin enrichment. For each IP sample, 5 μl of Dynabeads MyOne Streptavidin T1 (Thermo Fisher, 65602) were washed with 1× B&W buffer and resuspended in 50 μl of 2× B&W buffer (10 mM Tris-HCl pH 7.4, 1 mM EDTA, 2 M NaCl, 0.1% Tween-20). The bead suspension (50 μl) was mixed with 50 µl of biotinylated DNA and incubated for 15 minutes at room temperature. Beads were then washed five times with 100 μl of 1× B&W buffer and resuspended in 28 μl of nuclease-free water for IP library amplification. The 5µl of total sample was brought to 28 µl with 23 µl of nuclease-free water. For PCR amplification, each 28 µl of total or IP sample was combined with 22 µl of PCR mix containing 2 µl each of 10 µM barcoded i5 and i7 primers, 10 µl of 5× HiFi buffer, 1.5 µl of 10 mM dNTPs, 1 µl of KAPA HiFi polymerase and 5.5 µl of H₂O (Roche, 07958846001), for a final reaction volume of 50 µl. PCR cycling conditions were: 58 °C for 5 minutes, 72 °C for 5 minutes, 95 °C for 10 minutes; followed by 12 cycles of 98 °C for 10 seconds and 60 °C for 10 seconds; then 72 °C for 1 minutes, ending with a 12 °C hold. Final libraries were purified using HighPrep paramagnetic beads (MagBio, AC-60500) at a 1.3:1 bead-to-sample ratio. A step-by-step protocol for KAS-CUT&Tag is available from Bio-protocol^49^.

### DNA sequencing and data processing

Library size distributions and molar concentrations were assessed using an Agilent 4200 TapeStation. Libraries were pooled to ensure equal representation and adjusted to the final concentration recommended by the manufacturer. Paired-end 50 × 50 bp sequencing was performed on an Illumina NovaSeq X Plus platform by the Fred Hutchinson Cancer Center Genomics Shared Resources. Sequencing data were processed as described. (https://www.protocols.io/view/cut-amp-tag-data-processing-and-analysis-tutorial-e6nvw93x7gmk/v1).

For processing sequencing data, adapter sequences were trimmed from 50 bp paired-end reads using Cutadapt 4.4^50^ with the specified parameters “-j 8 --nextseq-trim 20 -m 20 -a AGATCGGAAGAGCACACGTCTGAACTCCAGTCA -A AGATCGGAAGAGCGTCGTGTAGGGAAAGAGTGT -Z”

We used Bowtie2 2.5.1^51^ to map the paired-end 50 bp reads to the hg19 human genome reference sequence from UCSC with parameters “--very-sensitive-local --soft-clipped-unmapped-tlen --dovetail --no-mixed --no-discordant -q --phred33 -I 10 -X 1000”.

Fraction-normalized count tracks were generated in bedGraph format using the genomecov function of BEDTools (version 2.30)^52^ and converted to bigWig format using bedGraphToBigWig. This track is computed as the fraction of counts at each base pair scaled by the size of the hg19 reference sequence (3,095,693,983 bp) so that if the counts were uniformly distributed across the reference sequence there would be one at each position. This normalization enables the identification of genomic regions enriched for protein epitopes. BigWig tracks were visualized using the Integrated Genome Viewer. Heatmaps were generated using deepTools (version 3.5.1)^53^ with the computeMatrix and plotHeatmap functions.

Modified Bland–Altman plots were computed as x=(T+N)/2 and y=(T-N) between type (T) and corresponding control (N)^54,55^. The values used for T and N were the average of the fraction-normalized track values within 2-kb regions around the TSSs of protein-coding genes, calculated using bedtools 2.30 “intersect”. Alignment and fraction-normalized count scripts are available at: https://doi.org/10.5281/zenodo.20571836.

### Replication timing of histone genes

We identified 24 human cell lines with both replication timing and RNA-seq data in the ENCODE portal^26^. For these cell lines, ENCODE released 51 wavelet-smoothed replication timing signal tracks (hg19): Repli-chip (37 tracks)^27^, six-fraction Repli-seq (9 tracks)^25^ and early/late Repli-seq (5)^28^. Annotations for 20,176 protein-coding genes are from GENCODE v44 lifted to GRCh37, to match the hg19 coordinates of the replication timing tracks. The 66 replication-coupled histone genes in HIST1 (52), HIST2 (10), HIST3 (3) and HIST4 (1) were curated based on RefSeq transcript annotations. Four additional genes were excluded because they have longer, multi-exon transcript variants. For the replication timing of each gene, we used the mean signal over its transcription start site (TSS) ± 5 kb. Each track was oriented so that high signal indicates early replication. Replication timing per gene is 1 minus the mid-rank percentile signal among the mean signals of consecutive 10 kb bins over chromosomes 1-22 and X (0, earliest; 1, latest) and reflect the median across replicates per cell line. For each cell line, the top 5% of protein-coding genes were selected based on mean transcripts per million across RNA-seq replicates (ENCODE RSEM gene quantifications), after excluding the 66 replication-coupled histone genes and the four additional histone genes. We compared the median replication timing of the 66 replication-coupled histone genes and of those within each histone cluster with that of all other protein-coding genes and the top 5% of expressed genes per cell line using a paired two-sided Wilcoxon signed-rank test.

### Nascent transcription timing in HeLa cells

We used ethynyl uridine (EtU)-labeled nascent RNA sequencing data from HeLa cells synchronized at the G1/S transition and collected during early, mid and late S phase (GEO GSE92250; SOLiD color-space reads)^36^. Reads were trimmed to 35 colors and aligned to hg19 plus the human rDNA repeat (GenBank U13369) with Bowtie 1.1.2^56^ in color-space mode (-C -3 40 -n 2 -l 25 -e 140 -m 1 --best --strata), keeping uniquely aligned reads. Reads mapping to protein-coding gene bodies (gene start to end, exons and introns) were counted with featureCounts 2.0.3^57^. Read counts were normalized to transcripts per million (TPM) by dividing the read count for each gene by its gene-body length and scaling each library so that the sum of TPM values across all nuclear protein-coding genes was 10^6^. The nascent transcription timing score of each gene was calculated as (M/2 + L)/(E + M + L) for genes with at least 20 reads in total across the three S-phase libraries, where E, M and L are the TPM values in early, mid and late S phase, respectively. Scores range from 0 (all signal in early S phase) to 1 (all signal in late S phase). HeLa replication timing is the ENCODE HeLa-S3 track (ENCFF001GPB) on the scale described above. We analyzed the 13,296 protein-coding genes with a nascent transcription timing score, a mean S-phase TPM above 0 and a replication timing value. These include 58 of the 66 replication-coupled histone genes (HIST1, 45; HIST2, 10; HIST3, 2; HIST4, 1), with the remaining 8 excluded because they had fewer than 20 reads.

To compare replication timing (RT), non-histone genes were matched to replication-coupled histone genes for transcription levels (TPM), nascent transcription timing (TT), or both. To compare TT, non-histone genes were matched for TPM, RT, or both. Non-histone genes were selected from a pool of 13,230 genes after excluding the 66 replication-coupled histone genes, the 4 other histone genes and 5 histone variant genes (*H3-3A*, *H3-3B*, *H2AX*, *H2AZ1*, *H2AZ2*). For each matching criterion, three non-histone genes were matched to each of the 58 replication-coupled histone genes without replacement, yielding 174 non-histone genes per matched group. Nearest-neighbor matching was based on percentile ranks within the non-histone gene pool for one variable or Euclidean distances between percentile ranks for two variables. All comparisons between replication-coupled histone genes and matched non-histone genes used a two-sided Mann–Whitney U test (normal approximation with tie and continuity corrections).

## Code availability

Analysis code of previously published replication and transcript timing data is available at: https://github.com/jacob-greene/hlb-rt-paper.

## Acknowledgements

We thank J. Henikoff for help with processing and analysis of sequencing data, C. Codomo for assistance with sequencing library pooling, T. Bryson and D. Xu for technical support. We also thank members of the Henikoff laboratory for their valuable feedback and discussions throughout the course of this work. We thank L. Schroeder and H. West-Foyle at the Fred Hutch Cellular Imaging Facility for assistance with the Leica Stellaris 8 scanning confocal microscope and fluorescence image analysis.

## Author Contributions

W.W. designed the study and implemented the experiments. W.W. and J.G conducted the computational analyses. W.W. wrote the manuscript with input from J.G., K.A., and S.H. R.O.A, K.A. and S.H. supervised the project.

---

**Fig. S1.**
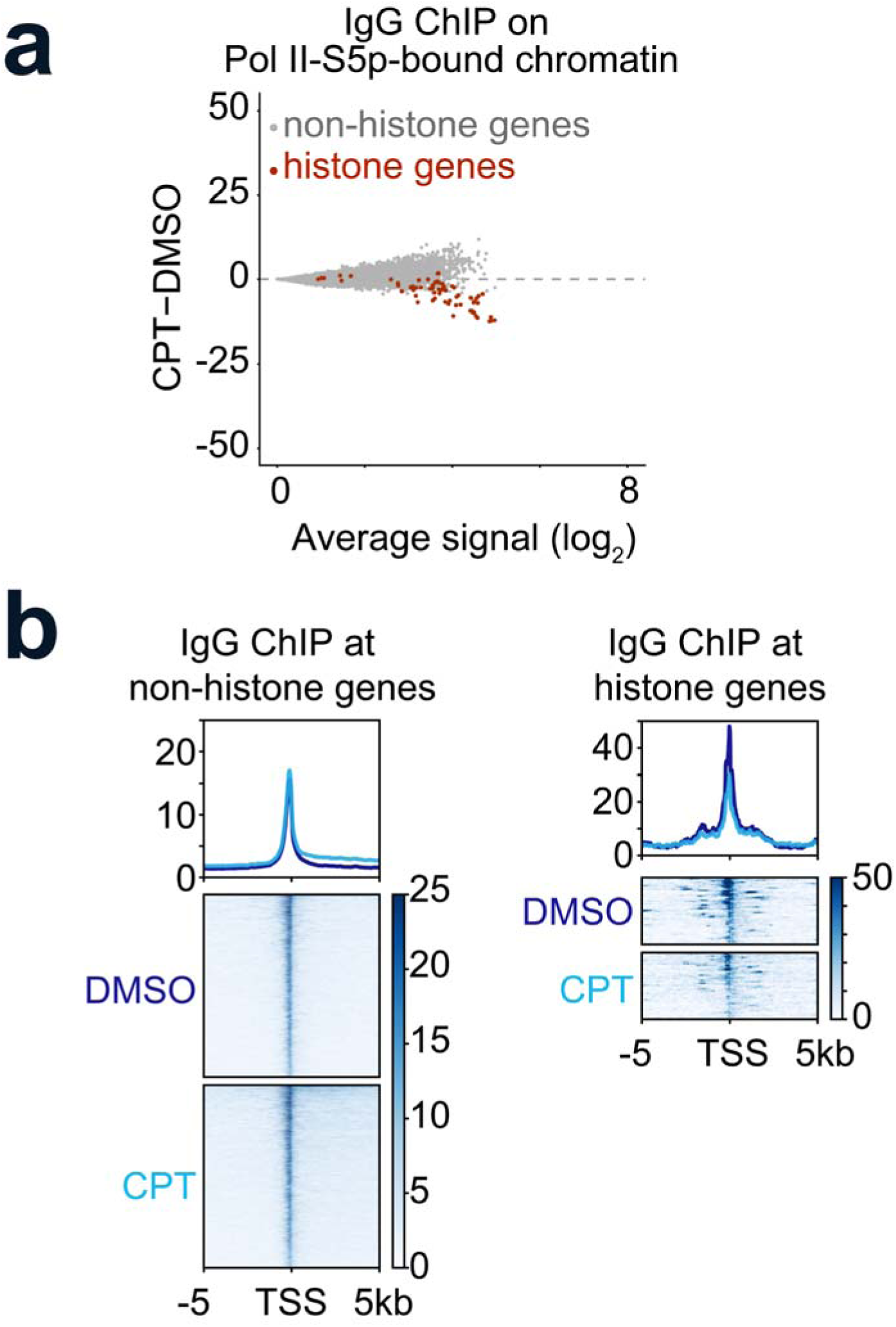
IgG ChIP background is unaffected by CPT treatment. **a,** Modified Bland–Altman plot showing normalized IgG ChIP count differences on Pol II-Ser5p-bound chromatin between CPT- and DMSO-treated GM12878 cells on the *y*-axis and their mean normalized counts on the log_2_-scaled *x*-axis. Replication-coupled histone genes are highlighted in red. **b,** Average profiles (top) and tornado heatmaps (bottom) of IgG ChIP signals on Pol II-Ser5p-bound chromatin centered on the TSSs of transcribed protein-coding genes, separated into non-histone genes (n = 3,799) and histone genes (n = 60), in DMSO- and CPT-treated GM12878 cells. Each row represents one gene. GM12878 cells were treated with DMSO or 5 μM CPT for 1 hour.

**Fig. S2.**
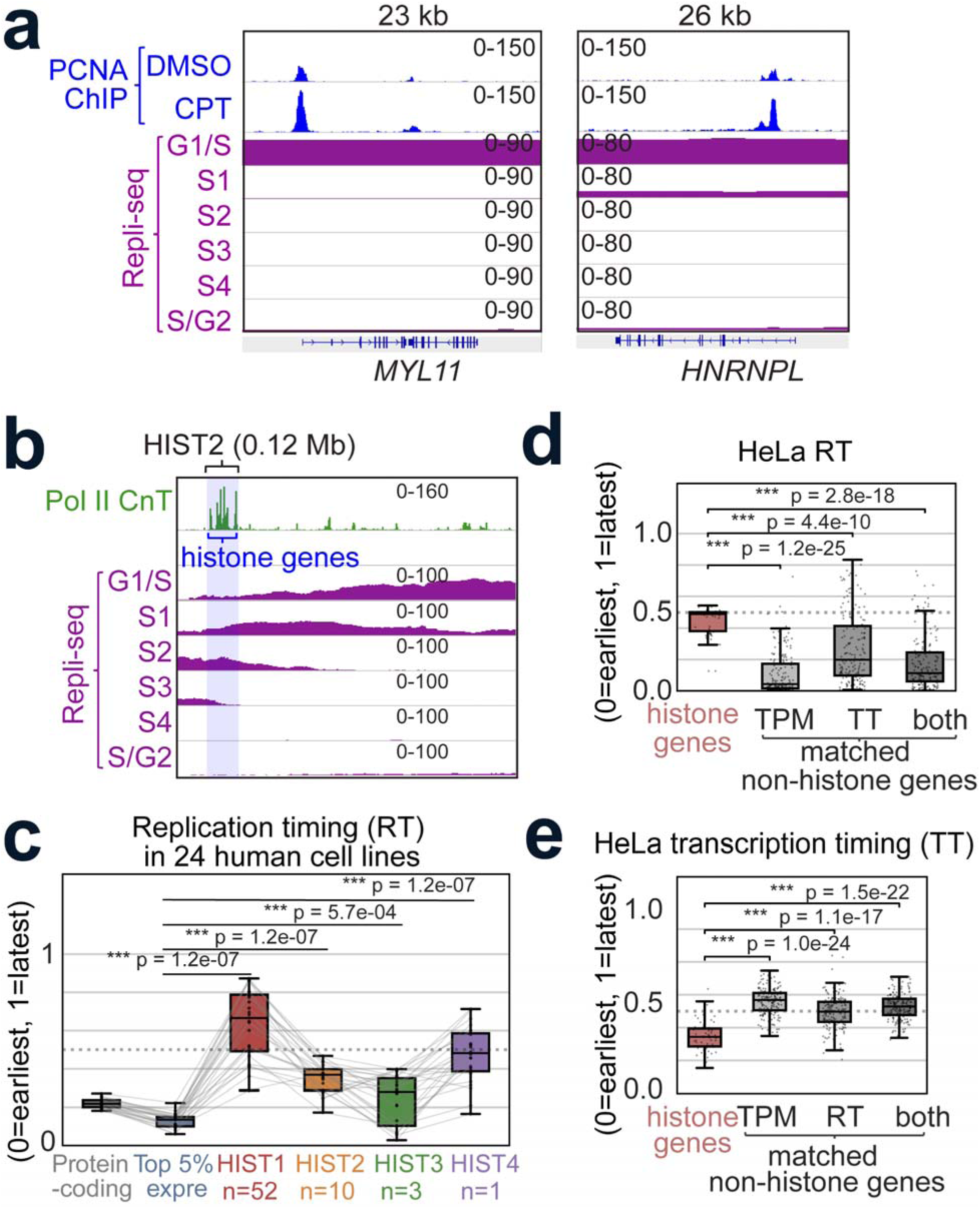
Temporal coordination of transcription and replication at histone genes. **a,** PCNA ChIP tracks on Pol II-Ser5p-bound chromatin and ENCODE Repli-seq tracks^25^ across six cell-cycle fractions at *MYL11*, *HNRNPL* and U1 snRNA gene clusters in GM12878 cells. For CUT&RUN.ChIP, cells were treated with DMSO or 5 μM CPT for 1 hour. **b,** Pol II CUT&Tag track and ENCODE Repli-seq tracks^25^ across the chromosomal region encompassing HIST2 in GM12878 cells, as in Fig. 3a. **c,** Replication Timing (RT) across 24 human cell lines, as in Fig. 3b, with replication-coupled histone genes analyzed separately for each histone gene cluster (HIST1-HIST4). **d,** RT of replication-coupled histone genes (n = 58) and non-histone genes matched for transcription levels (TPM), for transcription timing (TT), or for both (n = 174 per matched group). **e,** TT of replication-coupled histone genes (n = 58) and non-histone genes matched for TPM, for RT, or for both (n = 174 per matched group). In d and e, three non-histone genes were matched to each histone gene for each matching criterion using nearest-neighbor matching based on percentile ranks without replacement and groups were compared using the two-sided Mann–Whitney U test.

**Fig. S3.**
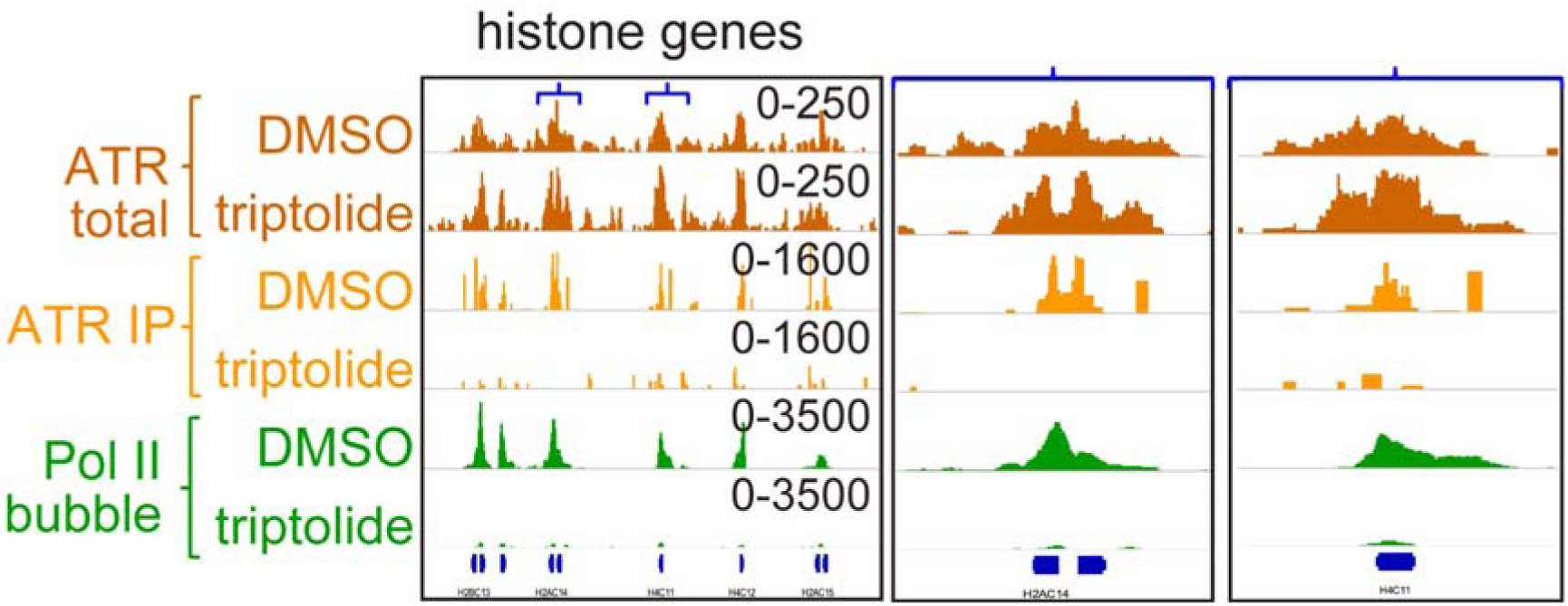
ATR occupancy at histone genes is independent of ssDNA. ATR-targeted KAS-CUT&Tag total and IP tracks and Pol II transcription bubble tracks at representative histone genes in GM12878 cells treated with DMSO or 10 μM triptolide for 1 hour. Transcription bubbles were mapped by Pol II-targeted KAS-CUT&Tag IP libraries. Brackets indicate the enlarged genomic regions.

**Fig. S4.**
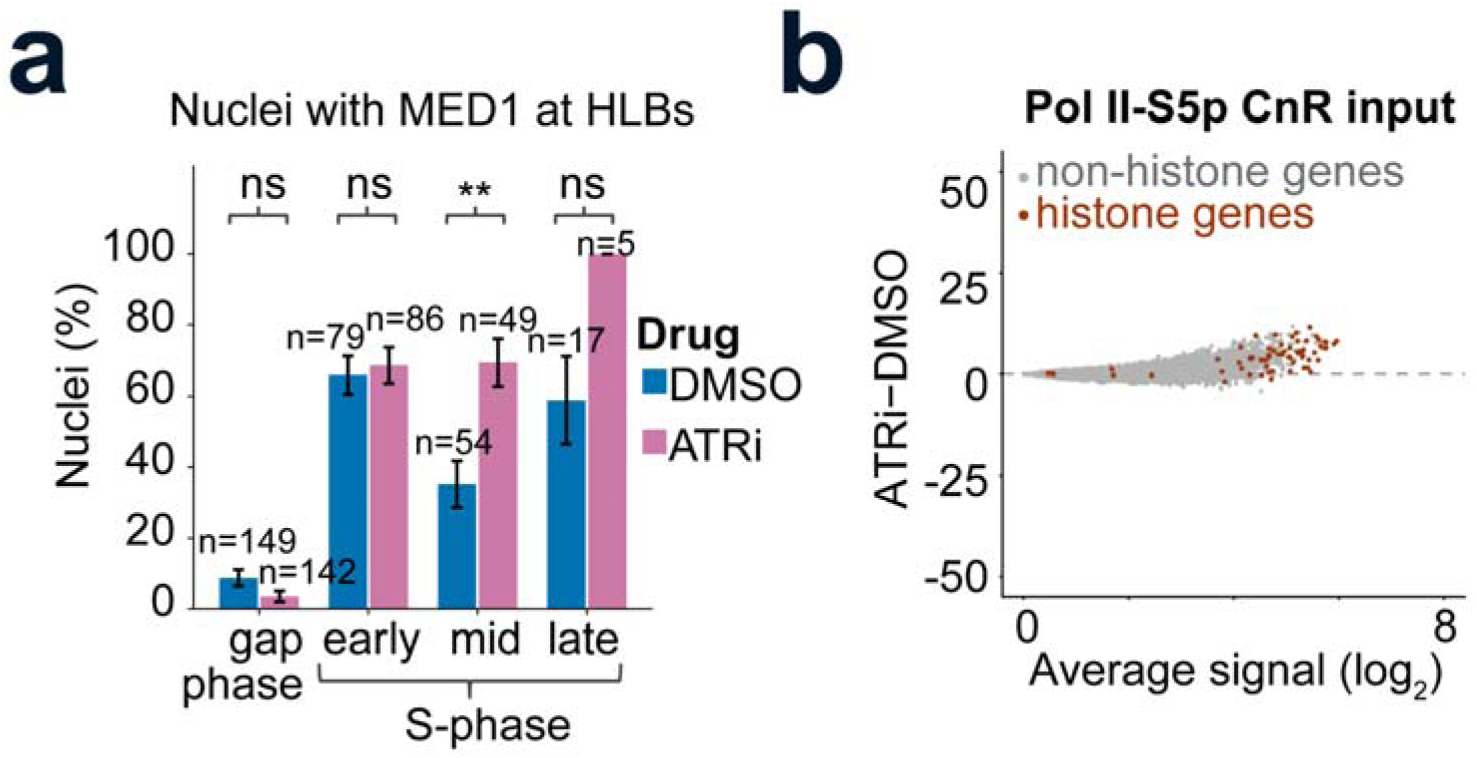
ATR inhibition prolongs MED1 retention at HLBs into mid-S. **a,** Percentage of GM12878 nuclei with at least one MED1–NPAT colocalized focus following treatment with DMSO or the ATR inhibitor AZD6738 (ATRi; 5 μM, 2 h). EdU staining patterns distinguished early, mid- and late S phase, whereas EdU-negative interphase nuclei were classified as gap-phase nuclei. Error bars indicate the standard error of the mean, and *n* denotes the number of nuclei analyzed. Differences between DMSO and ATRi at each cell-cycle stage were assessed using Fisher’s exact tests with Holm correction for multiple comparisons (**, adjusted *P* <0.01; ns, not significant, adjusted *P* ≥ 0.05). **b,** Modified Bland–Altman plot showing normalized Pol II-Ser5p CUT&RUN input count differences between ATRi- and DMSO-treated GM12878 cells on the *y*-axis and their mean normalized counts on the log_2_-scaled *x*-axis. Replication-coupled histone genes are highlighted in red.

